# TFIID-dependent and Core-SAGA-dependent Transcription by RNA Polymerase II in Eukaryotes

**DOI:** 10.64898/2026.12.07.771578

**Authors:** Lingbo Li, Haolin Liu, Shasha Shi, Qianqian Zhang, Dylane Detilleux, Dominique Helmlinger, Haitao Li, Rui Zhao, Gongyi Zhang

## Abstract

We previously discovered that fragile nucleosomes (pan-acetylated, pan-phosphorylated, or both acetylated and phosphorylated) are essential for RNA Polymerase II (Pol II) to transcribe in all eukaryotes (Li, Hunter et al. 2025). More recently, we found that a novel type of fragile nucleosome, the tailless nucleosome generated by JMJD5 from arginine-methylated nucleosomes, is ubiquitous within the gene bodies of all Pol II pausing-regulated genes, including a large number of coding genes and coupled non-coding genes in animals (Li, Mei et al. 2026). Based on a series of discoveries from our group and others, we proposed a novel transcription regulation mechanism that exists only in the animal kingdom (Zhang 2026). However, how general transcription factors work together to help Pol II choose between pan-acetylated and pan-phosphorylated nucleosomes before it elongates along gene bodies remains unexplored. In this report, we show that pan-acetylation of nucleosomes is initiated by the Core-SAGA-dependent transcription elongation-initiation complex coupled with the CDK8 module, while pan-phosphorylation of nucleosomes is initiated by the TFIID-dependent transcription elongation-initiation complex coupled with the CDK7 module. We identify a novel Core-SAGA-dependent transcription elongation-initiation complex that works independently of the TFIID-dependent transcription elongation-initiation complex. These findings reveal the working mechanisms of the two main modes of Pol II transcription regulation in eukaryotes, which are coupled with the activities of cyclin-dependent kinases (CDK7/8/9/10/11/12/13) on the CTD of Pol II.

## Introduction

Transcription lies at the heart of the central dogma of molecular biology. Transcription regulation in bacteria is relatively simple. Transcription factors recruit RNA polymerases (RNAPs) to the promoters of target genes to activate their transcription. RNAPs initiate transcription with the help of sigma factors. The binding of NusG (the ortholog of eukaryotic Spt5) to the initiated RNAP forms a stable elongation complex (NusG locks together the two relatively mobile major subunits of RNAP, beta and beta prime, which form its catalytic core (Kang, Mooney et al. 2018, Zhang 2026). When RNAPs reach the transcription termination site, the termination signal in the nascent RNA recruits the helicase Rho (Sen1 in yeast) (Hazelbaker, Marquardt et al. 2013, Zhang 2026), which pushes NusG off the stable RNAP elongation complex. Without NusG, the elongating RNAP falls off the DNA, and transcription terminates (Zhang 2026). The same is true for RNA Polymerase II (Pol II) in eukaryotes, from which Spt4/5 can be pushed off by the helicase Senataxin at termination sites (Zhang 2026). RNAPs are functionally and structurally conserved from bacteria to humans (Zhang, Campbell et al. 1999, Cramer, Bushnell et al. 2000), although a unique transcription regulation mechanism distinguishes animals from yeast (Li, Mei et al. 2026, Zhang 2026). However, the presence of nucleosomes makes transcription regulation in eukaryotes highly complicated. Since the first characterization of the three RNA polymerases (Pol I, Pol II, and Pol III) by Dr. Robert Roeder (Roeder and Rutter 1969) and Dr. Pierre Chambon (Mandel and Chambon 1969) more than five decades ago, the regulation of eukaryotic transcription has remained puzzling, despite numerous groundbreaking discoveries, especially regarding Pol II. One major point of confusion is how Pol II transcription is initiated. The current view is that a group of general transcription factors, including TBP, TFIIA, TFIIB, TFIID, TFIIE, TFIIF, TFIIH, TFIIS, Mediator, and the CDK7 module, is essential for Pol II transcription initiation. However, accumulating data suggest that this model is incomplete and needs to be revisited. An early report showed that core Pol II can synthesize short RNA chains in the presence of only TBP, TFIIA, TFIIB, and TFIIF (Serizawa, Conaway et al. 1993). This suggests that these few basic components are sufficient to recapitulate the function of bacterial RNAP. These data are consistent with the nearly identical structures of bacterial RNAP (Zhang, Campbell et al. 1999) and eukaryotic Pol II (Cramer, Bushnell et al. 2000), suggesting that the core enzymes from both bacteria and eukaryotes can initiate RNA synthesis with only a few cofactors. Furthermore, it suggests that the formation of a phosphodiester bond between two nucleotides and the synthesis of short RNA fragments (Pol II initiation) do not require the additional components TFIID, TFIIE, TFIIH, Mediator, the CDK7 module, or the CDK8 module. A recent structure of Pol II in complex with all of these general factors (TFIID, TFIIE, TFIIH, Mediator, and CDK7, in addition to TBP, TFIIB, and TFIIF) showed that the TFIID-containing Pol II complex (originally defined as the pre-initiation complex, PIC) actually forms a platform that helps the CDK7 module act on Ser5-CTD within the heptad repeats of Rpb1 of Pol II to generate phosphorylated Ser5-CTD of Pol II (Ser5ph-CTD of Pol II) (Chen, Qi et al. 2021). It is well established that phosphorylation of Ser5-CTD of Pol II not only generates docking sites for the recruitment of other cofactors, such as the m7G RNA-capping complex, but also converts the phase-separated long heptad repeats of the Pol II CTD into a solvent-accessible platform (Boehning, Dugast-Darzacq et al. 2018) for further phosphorylation by other cyclin-dependent kinases and for the docking of other cofactors, such as splicing and termination complexes (Liu, Li et al. 2025, Zhang 2026). An early groundbreaking discovery from Jerry Workman’s group showed that the SAGA complex shares a group of TBP-associated proteins (TAFs) with the TFIID complex (Grant, Schieltz et al. 1998). Two other groundbreaking but underappreciated studies showed that some TAF components (Taf5/Taf6/Taf9/Taf10/Taf12) occupy the active promoters of some genes at almost twice the level of other components (Taf1/Taf2/Taf3/Taf4/Taf11/Taf13) (Kuras, Kosa et al. 2000, Li, Bhaumik et al. 2000). Taf5/6/9/10/12 were also found in the SAGA complex (Lee, Causton et al. 2000, Sanders and Weil 2000). A detailed composition of the SAGA complex was characterized by Anthony Weil’s group (Sanders, Jennings et al. 2002). Franklin Pugh’s group showed that TFIID-dependent transcription and SAGA-dependent transcription work independently (Huisinga and Pugh 2004). This concept has been further supported by their recent work (Rossi, Kuntala et al. 2021, Timmers 2021). Interestingly, one of their studies showed that a group of constitutively active genes lacks the SAGA complex at their promoter regions (Mittal, Lang et al. 2022), further supporting the existence of separate SAGA-dependent and TFIID-dependent regulation in eukaryotes. However, because of the acetylation marks at the promoters of TFIID-dependent genes, the authors did not clearly distinguish the two independent mechanisms in their final conclusion, which may have led them to incorporate SAGA into the TFIID-dependent initiation model (Mittal, Lang et al. 2022). Notably, Randall Morse’s group was the first to propose two completely independent transcription initiation complexes, TFIID-dependent and SAGA-dependent (Ansari, Ganapathi et al. 2012). In another study from Steve Hahn’s group, acute removal of major components from either the TFIID complex or the SAGA complex showed that ∼13% of genes are predominantly regulated by the SAGA complex, while the majority of genes (∼87%) are regulated by the TFIID complex alone (Donczew, Warfield et al. 2020), suggesting that the two regulatory mechanisms have distinct target-gene preferences. Another underappreciated discovery from Michael Meisterernst’s group showed that VP16-mediated activation recruited only a Mediator containing Med1 and Med7 but lacking CDK8, Med15, and Med25, suggesting that two forms of Mediator must exist in vivo (Uhlmann, Boeing et al. 2007). These serendipitous results further suggest that there exists another form of Mediator coupled with the CDK8 module and SAGA, given that TFIID is well established to associate with the CDK7 module, while the CDK8 module was reported to associate with Mediator and positively regulate the activities of Pol II (Andrau, van de Pasch et al. 2006, Donner, Szostek et al. 2007). Interestingly, CDK8 has been regarded as a repressor of Pol II activity since its characterization (Hengartner, Myer et al. 1998, Sun, Zhang et al. 1998, Akoulitchev, Chuikov et al. 2000, Osman, Mohammad et al. 2021), even though CDK8 (Srb10) was found to phosphorylate the CTD of Pol II in vivo (Hengartner, Myer et al. 1998). It remains a significant puzzle regarding the exact function of the CDK8 module in the field. Recently, we found that there are four major forms of fragile nucleosomes along gene bodies for Pol II to transcribe in eukaryotes: “tailless nucleosomes”, pan-acetylated nucleosomes, pan-phosphorylated nucleosomes, and nucleosomes with both modifications, which are essential for Pol II to transcribe smoothly along gene bodies (without nucleosomal barriers), suggesting that all epigenetic modifications serve the activities of Pol II in all eukaryotes (Li, Hunter et al. 2025). These results unify two major fields: transcription and epigenetics. We also discovered that CDK11/10 are the orthologs of the yeast kinase Bur1, which had long been mistakenly regarded as the ortholog of metazoan CDK9 (Li, Hunter et al. 2025), whereas CDK9 is unique to metazoans and may bypass CDK10/11 and CDK12/13 to generate transcriptionally active Pol II specifically at Pol II pausing-regulated genes, both coding and non-coding (Liu, Li et al. 2025, Li, Mei et al. 2026, Zhang 2026). These results provide a unified view of the stepwise activities of cyclin-dependent kinases in regulating Pol II after the actions of the CDK7 and CDK8 modules, which had remained poorly understood. Most importantly, we found that most, if not all, regulatory non-coding genes exist to silence target genes in a temporal and spatial manner during development or in response to environmental stimuli (Li, Mei et al. 2026). In this report, we show that pan-phosphorylation of nucleosomes along gene bodies is initiated by the TFIID-dependent transcription elongation-initiation complex coupled with the CDK7 module, while pan-acetylation along gene bodies is initiated by the Core-SAGA-dependent transcription elongation-initiation complex coupled with the CDK8 module. We introduce the “Core-SAGA” concept in this essay, which includes TRRAP (animals)/Tra1 (yeast), Taf5, Taf6, Taf9, Taf10, Taf12, Spt3, Spt7, Spt8, Ada1, and Spt20, and acts as a universal platform to recruit the H2B deubiquitinase module, the GCN5 module, the NuA4 module, etc. Meanwhile, the regular SAGA complex is one of the complexes formed on Core-SAGA with the H2B deubiquitinase module and the GCN5 module. Furthermore, we found that both the CDK7 module-coupled TFIID elongation-initiation complex and the CDK8 module-coupled Core-SAGA complex work independently to phosphorylate Ser5 within all CTD heptad repeats of Pol II. We hope that these discoveries not only reveal the working mechanisms of the two modes of Pol II transcription regulation in eukaryotes but also resolve the ambiguity surrounding the functions of the CDK7 and CDK8 modules.

### In yeast, hyper-phosphorylation of nucleosomes is controlled by TFIID, while hyper-acetylation of nucleosomes is controlled by Core-SAGA components

We found that both pan-acetylation and pan-phosphorylation, or their combination, are essential for Pol II to overcome the resistance of nucleosomes along gene bodies (Li, Hunter et al. 2025). The corresponding author previously proposed that chromatin remodelers act as drivers that convey acetyltransferases to perform stepwise pan-acetylation along gene bodies (Zhang 2024). How pan-phosphorylation of nucleosomes along gene bodies is established during Pol II elongation remains unexplored. One possible mechanism is that some active Pol II molecules are always coupled with Spt6 (recruited by the CDK11/10-phosphorylated linker between the heptad repeats and the body of Rpb1 (Liu, Li et al. 2025), which could serve as a platform to recruit both RSKs/MSKs (responsible for H2B and H3) and Casein Kinase II (responsible for H2A and H4) (Liu, Li et al. 2025); this would differ from the mechanism that generates pan-acetylation. A fundamental question that remains is whether distinct initiation complexes underlie these two major mechanisms in eukaryotes. Based on the discoveries discussed in the Introduction and our recent identification of the two major fragile nucleosomes (hyperacetylated and hyperphosphorylated), we hypothesize that the generation of these fragile nucleosomes is triggered by different initiation complexes. Using yeast strains (gifts from Dr. Steve Hahn’s group) generated in Steve Hahn’s group in which major components of either TFIID or Core-SAGA carry an auxin-inducible degron (AID) tag (Donczew, Warfield et al. 2020), we examined changes in the two main modifications in yeast after acute removal of these critical components (whose knockouts are lethal). To our surprise, acute removal of both Spt3 and Spt20 from Core-SAGA led to complete loss of both H3K9 and H4K12 acetylation (**Fig. 1A, 1B**). Interestingly, the levels of both H3K9 and H4K12 acetylation increased after acute removal of Taf1, a major component of the TFIID complex (**Fig. 1A, 1B**). This suggests that Core-SAGA controls nucleosome acetylation, and that upon Taf1 depletion, Taf1-regulated genes may be partially compensated by increased acetylation in yeast. On the other hand, acute removal of Taf1 led to a dramatic loss of phosphorylation of H3, H2A, and H4 (**Fig. 1C**), while acute removal of Spt3 and Spt20 had little or no effect on phosphorylation levels (**Fig. 1C**). This suggests that pan-phosphorylation of nucleosomes is controlled by the TFIID complex. From these data, we conclude that pan-acetylation of nucleosomes is controlled by the Core-SAGA complex, while pan-phosphorylation of nucleosomes is controlled by the TFIID complex.

**Figure 1.**
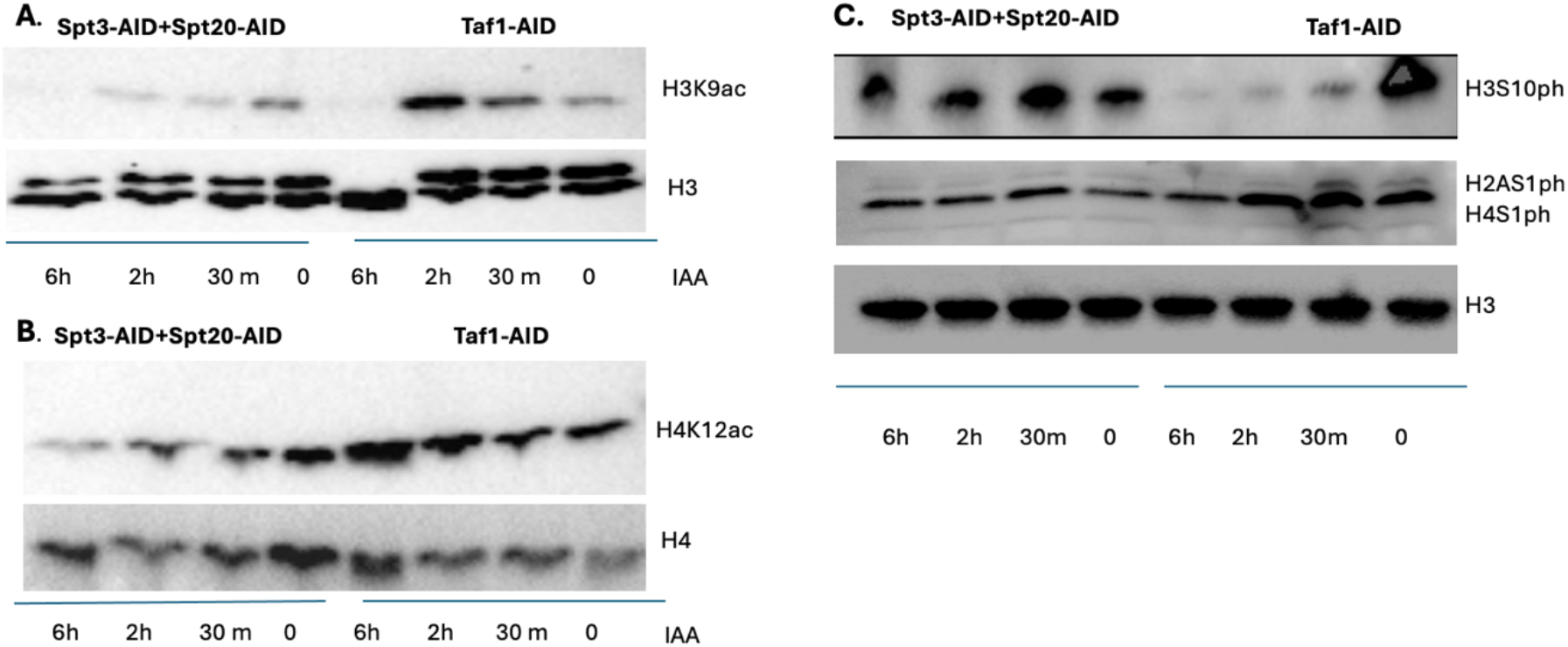
Changes in H3K9ac, H4K12ac, H3S10ph, and H2AS1ph/H4S1ph upon degradation of Taf1 and Spt3/Spt20 in yeast. A. The level of H3K9ac drops upon depletion of Spt3 and Spt20 but not upon depletion of Taf1. B. The level of H4K12ac drops upon degradation of Spt3 and Spt20 but not upon depletion of Taf1. C. The levels of H3S10ph, H2AS1ph, and H4S1ph drop upon depletion of Taf1 but not upon depletion of Spt3 and Spt20.

### In human cells, pan-phosphorylation of nucleosomes is controlled by Taf1-coupled TFIID, while pan-acetylation of nucleosomes is controlled by TRRAP-coupled Core-SAGA

As we reported, both pan-acetylation of nucleosomes and pan-phosphorylation of nucleosomes, or their combination, are essential for Pol II to transcribe in all eukaryotes (Li, Hunter et al. 2025). We expected TFIID and Core-SAGA to work similarly in metazoans. To test this hypothesis, we carried out similar experiments using a slightly different approach. It is well established that TRRAP, the ortholog of yeast Tra1, is always associated with the metazoan orthologs of yeast Core-SAGA, SAGA, and NuA4 (Liu, Tesfai et al. 2003, Zhao, Loewenstein et al. 2017). Acute removal of TRRAP should therefore have consequences similar to removal of Spt3 and Spt20 in yeast. This turned out to be the case. Acute removal of TRRAP via an AID tag (**Fig. S1**) led to a dramatic loss of acetylation of both H3 and H4 (**Fig. 2A, 2B**) in a TRRAP-AID HCT116 cancer cell line (Detilleux, Raynaud et al. 2022). Because Taf1 is conserved from yeast to humans, we expected acute removal of Taf1 in human cells to give results similar to those in yeast. This was also the case. A newly developed PROTAC degrader (ZS3-025) (a gift from Drs. Ernst Schonbrunn and Justin M. Lopchuk of Moffitt Cancer Center) specific for the bromodomain of Taf1 in higher eukaryotes led to complete loss of Taf1 in human cancer cells after 6–10 hours of incubation (Chen, Shultz et al. 2025)(**Fig. S1 and Fig. S2**). As expected, the loss of Taf1 was also accompanied by loss of H3, H2A, and H4 phosphorylation, with or without TRRAP (**Fig. 2C**). Interestingly, when the cells were grown for 24 hours, the levels of H3S10ph, H2AS1ph, and H4S1ph recovered, especially for H2AS1ph and H4S1ph with or without TRRAP (**Fig. 2C)**. We believe that the efficacy of the PROTAC candidate ZS3-025 lasts less than 24 hours in HCT116 cells. These results suggest that the Taf1-containing TFIID complex is also essential for the generation of pan-phosphorylation of nucleosomes in metazoans. From these data, we conclude that the TRRAP-coupled Core-SAGA complex is required to regulate the pan-acetylation of nucleosomes in higher eukaryotes, while Taf1-coupled TFIID is required for pan-phosphorylation of nucleosomes.

**Figure 2.**
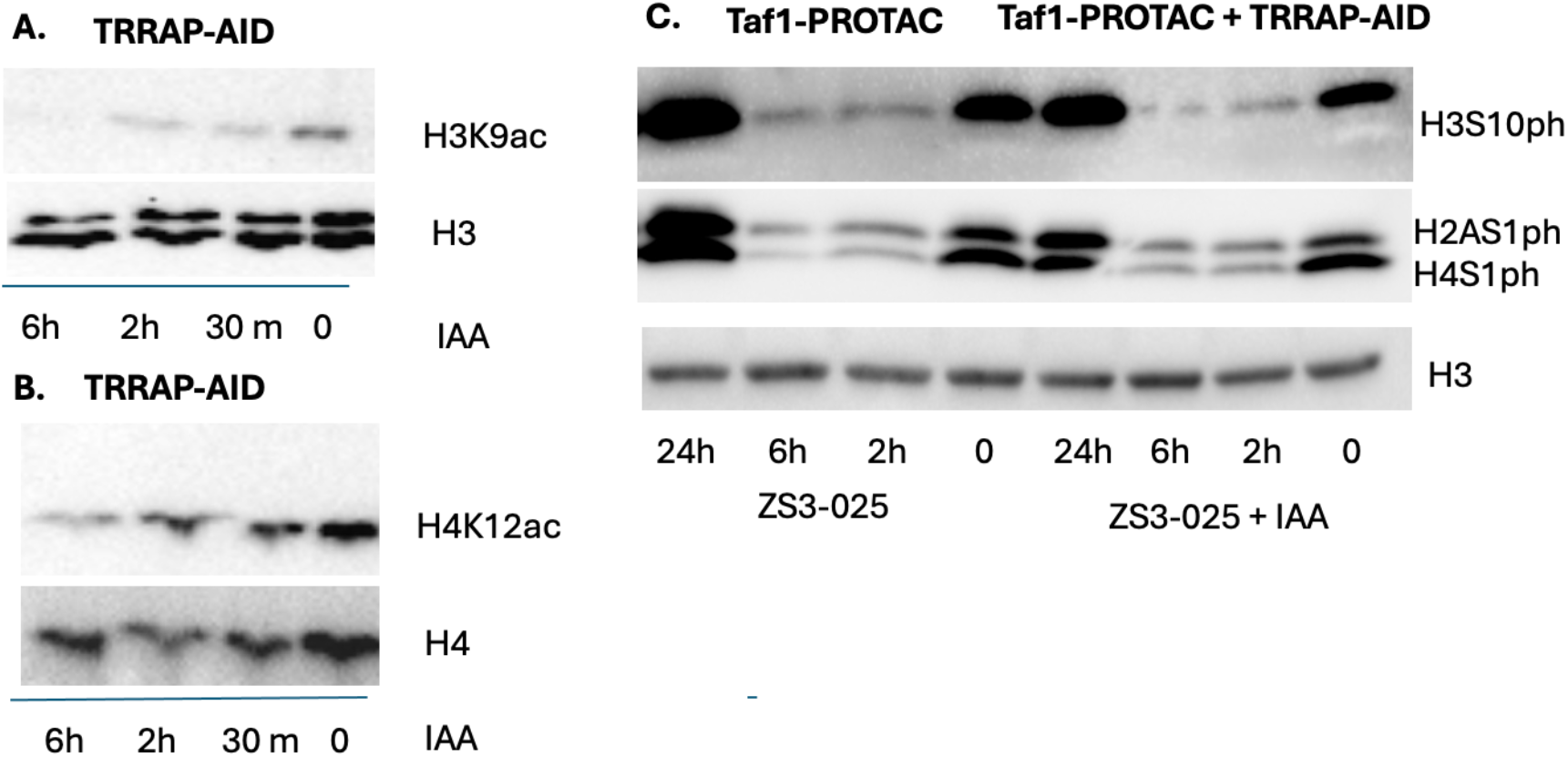
Changes in H3K9ac, H4K12ac, H3S10ph, H2AS1ph, and H4S1ph with the degradation of TRRAP and Taf1 in HCT116 cells. A. The level of H3K9ac drops dramatically after degradation of TRRAP. B. The level of H4K12ac drops dramatically after degradation of TRRAP. C. The levels of H3S10ph, H2AS1ph, and H4S1ph drop dramatically after depletion of Taf1, with or without TRRAP. However, the levels recover after 24 hours, likely due to loss of activity of the PROTAC ZS3-025.

### The CDK7 module is coupled with TFIID, while the CDK8 module is coupled with Core-SAGA

It is well established that CDK7 is responsible for the generation of phosphorylated Ser5-CTD of Pol II in vivo, while the exact function of CDK8 remains ambiguous (Tassan, Jaquenoud et al. 1995). CDK8 is currently regarded as a kinase that inhibits Pol II activity, competing with CDK7 through mutually exclusive binding to Mediator (Poss, Ebmeier et al. 2013, Nemet, Jelicic et al. 2014), although several reports have shown that CDK8 phosphorylates the CTD of Pol II and prefers Ser5-CTD of Pol II in vitro (Rickert, Corden et al. 1999, Ramanathan, Rajpara et al. 2001) and in vivo (Hengartner, Myer et al. 1998, Donner, Ebmeier et al. 2010). During the characterization of fragile nucleosomes, we found incidentally that DRB (5,6-dichloro-1-β-D-ribofuranosylbenzimidazole) completely abolishes the phosphorylation of Ser5-CTD of Pol II, whereas inhibition of either CDK7 alone or CDK8 alone does not affect the overall level of Ser5ph-CTD of Pol II (Li, Hunter et al. 2025). This suggests that another kinase, functionally redundant with CDK7, must generate Ser5ph-CTD of Pol II in eukaryotes when CDK7 activity is inhibited. We hypothesized that the CDK8 module could be this redundant kinase, responsible for phosphorylating Ser5-CTD of Pol II when the CDK7 module is absent, based on the reported in vitro and in vivo data of CDK8 (Hengartner, Myer et al. 1998, Rickert, Corden et al. 1999, Ramanathan, Rajpara et al. 2001, Donner, Ebmeier et al. 2010).

The dramatic loss of Ser5ph-CTD of Pol II after adding DRB suggests that DRB may block a critical functional component shared by the CDK7 module and the CDK8 module. XPB, a helicase of the TFIIH complex, was found to be the target of the widely used transcription inhibitor Triptolide, which binds XPB covalently and completely shuts down the phosphorylation of Ser5-CTD of Pol II in vivo (Titov, Gilman et al. 2011). Because covalent modification of XPB by Triptolide triggers the degradation of not only XPB but also Rpb1 of Pol II, it is ambiguous whether the complete loss of Ser5ph-CTD of Pol II is caused by inhibition of XPB or the degradation of Rpb1 carrying the Ser5ph-CTD. However, since DRB does not lead to the degradation of Rpb1 in our hands (Li, Hunter et al. 2025), we propose that DRB may also inhibit XPB of TFIIH to block the function of both the CDK7 module and the CDK8 module, which are responsible for the generation of Ser5ph-CTD of Pol II in all eukaryotes. In this regard, it is likely that when the CDK7 module is absent, the CDK8 module replaces it to phosphorylate the Ser5-CTD of Pol II, with both modules sharing TFIIH. Since the CDK7 module is always coupled with TFIID, the CDK8 module is likely coupled with Core-SAGA, as reported by Winston’s group (Larschan and Winston 2005). In our PRO-seq analysis after DRB treatment, we found that abortive short RNAs (∼10–200 nt) increased dramatically over the time course (10 min, 15 min, and 30 min) (Li, Hunter et al. 2025), whereas no such accumulation occurred after treatment with OTS964, a potent CDK11-specific inhibitor (CDK11 is essential for activation of CDK12/13) (Li and Hunter, unpublished) (Li, Hunter et al. 2025, Liu, Li et al. 2025). The data suggest that inhibition of phosphorylation of Ser5-CTD of Pol II does not affect the synthesis of short RNAs by Pol II. Most importantly, it is likely that the generation of Ser5ph-CTD of Pol II by both the CDK7 module and the CDK8 module is not needed for the initial synthesis of short RNAs by Pol II (abortive synthesis, or initiation) but is required only for subsequent elongation.

It is well established that the CDK7 module is always coupled with TFIID to form the pre-initiation complex (PIC) (Roeder 2019), which phosphorylates Ser5-CTD of all heptad repeats of Pol II. It is also well established that there are TFIID-dependent and SAGA-dependent modes of transcription. We therefore speculated that the CDK8 module may couple with the SAGA-dependent complex. To test this hypothesis, we predicted that acute removal of both the TFIID complex and the Core-SAGA complex would lead to complete loss of phosphorylation of Ser5-CTD of Pol II, whereas depletion of either complex alone would not abolish Ser5ph-CTD of Pol II. Indeed, depletion of either Spt3 and Spt20 or Taf1 did not change the overall level of Ser5ph-CTD of Pol II in yeast (**Fig. 3A**). Likewise, acute removal of either TRRAP or TAF1 alone did not lead to complete loss of Ser5ph-CTD of Pol II in animal cells (**Fig. S2**). However, depletion of both TRRAP (an essential component of the Core-SAGA complex) and TAF1 (an essential component of the TFIID complex) led to complete loss of Ser5ph-CTD of Pol II, similar to the effect of DRB addition (**Fig. 3B**).

**Figure 3.**
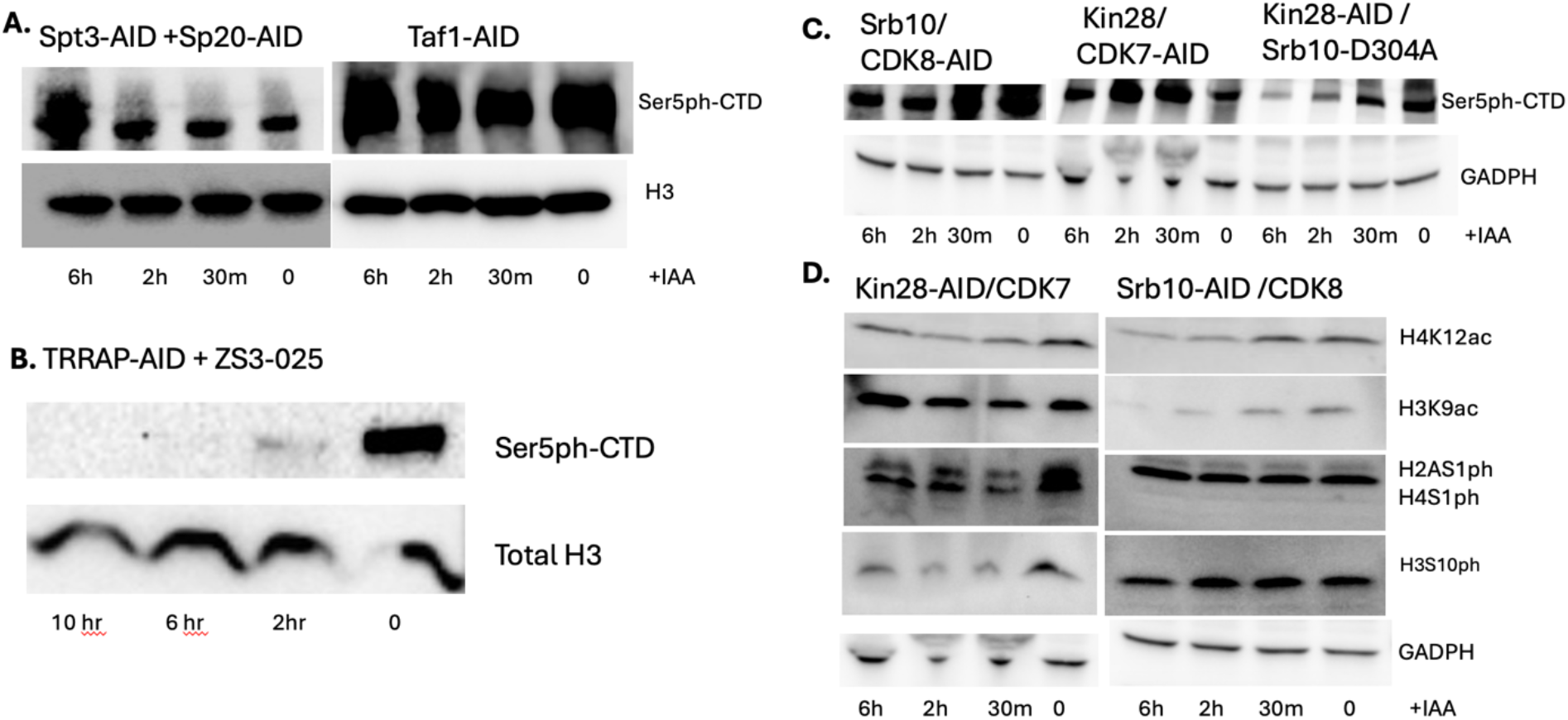
Both CDK7 and CDK8 are responsible for the generation of the Ser5-phosphorylated CTD of Pol II (Ser5ph-CTD of Pol II) in eukaryotes, and are coupled with nucleosome phosphorylation and acetylation, respectively. A. Depletion of Taf1 or Spt3/Spt20 alone barely affects the production of Ser5ph-CTD of Pol II in yeast. B. Depletion of both Taf1 and TRRAP leads to a dramatic drop in Ser5ph-CTD of Pol II in HCT116 cells. C. Depletion of CDK7 or CDK8 alone barely affects the level of Ser5ph-CTD of Pol II; depletion of both leads to a dramatic drop in Ser5ph-CTD of Pol II. D. Depletion of CDK7 leads to a drop in H3S10ph, H2AS1ph, and H4S1ph but has no effect on acetylation; conversely, depletion of CDK8 leads to a drop in H3K9ac and H4K12ac but has no effect on phosphorylation.

To further verify this result, we carried out acute removal of CDK7 (Kin28), CDK8 (Srb10), or both in yeast (**Fig. S3**). As predicted, acute removal of either CDK7 (Kin28) or CDK8 (Srb10) alone did not lead to loss of Ser5ph-CTD of Pol II. However, a kinase-dead mutation of CDK8 combined with acute removal of CDK7 led to a dramatic loss of Ser5ph-CTD of Pol II (**Fig. 3C**).

We propose that the CDK7 module is always coupled with the function of TFIID, while the CDK8 module is always coupled with the function of Core-SAGA. To test this hypothesis, we analyzed histone modifications under each condition. Depletion of Srb10 (CDK8) led to a drop in H3 and H4 acetylation (**Fig. 3D**) but had no effect on the phosphorylation of H3S10, H2AS1, and H4S1 (**Fig. 3D**). Conversely, depletion of Kin28 (CDK7) led to a drop in H3S10ph, H2AS1ph, and H4S1ph (**Fig. 3D**) but barely affected the levels of H3K9ac and H4K12ac (**Fig. 3D**). These data demonstrate that the CDK7 module functions with TFIID, whereas the CDK8 module functions with Core-SAGA.

### The models of the TFIID-dependent pre-elongation-initiation complex and the Core-SAGA-dependent pre-elongation-initiation complex

The TFIID-dependent pre-initiation complex (PIC) is well established and is considered by the transcription field to be the only pre-initiation complex in eukaryotes. This PIC (which we term PIC-I) consists of Pol II, TBP, TFIIA, TFIIB, TFIIF, TFIIE, TFIIH, Mediator, Taf5, Taf6, Taf9, Taf10, and Taf12, together with Taf1, Taf2, Taf3, Taf4, Taf8, Taf11, Taf13, and the CDK7 module (**Fig. 4A**). Based on our current data and those of others, we propose that a second PIC exists, the Core-SAGA-dependent pre-initiation complex, which we term PIC-II. PIC-II also contains Pol II, TBP, TFIIA, TFIIB, TFIIF, TFIIE, TFIIH, Mediator, Taf5, Taf6, Taf9, Taf10, and Taf12, together with TRRAP, Spt3, Spt7, Spt8, Ada1, Spt20, and the CDK8 module (**Fig. 4B**). Thus, a picture of two structurally different but functionally equivalent elongation-initiation complexes (both responsible for the phosphorylation of Ser5-CTD of Pol II) begins to emerge (**Fig. 4**). The TFIID-dependent pre-initiation complex I (PIC-I) may prefer TATA-less or GC-rich promoters (housekeeping genes) and is coupled with the recruitment of histone kinases to generate hyperphosphorylated nucleosomes along gene bodies. The Core-SAGA-dependent pre-initiation complex II (PIC-II) prefers TATA-rich or GC-poor promoters (stimulus-responsive genes) and is coupled with the recruitment of chromatin remodelers and acetyltransferases to generate hyper-acetylated nucleosomes (Zhang 2024). However, our recent work showed that a major group of genes (∼9,000 genes in human HEK293T cells) carries both acetylation and phosphorylation (Li, Hunter et al. 2025); this suggests that the two PICs can switch, with the Core-SAGA complex likely acting first and the TFIID complex taking over in later rounds of transcription (Zhang 2024). This observation suggests that promoter architecture (TATA-rich, or TATA-less but GC-rich) may not be essential, or at least not decisive, in determining which initiation complex is used. Recently, we found that a large number of regulatory non-coding genes (more than ∼ 29,000, if excluding transposons) are all controlled by the Core-SAGA complex, yet we observed little preference for TATA-rich sequences in their promoter regions (Li, Mei et al. 2026).

**Figure 4.**
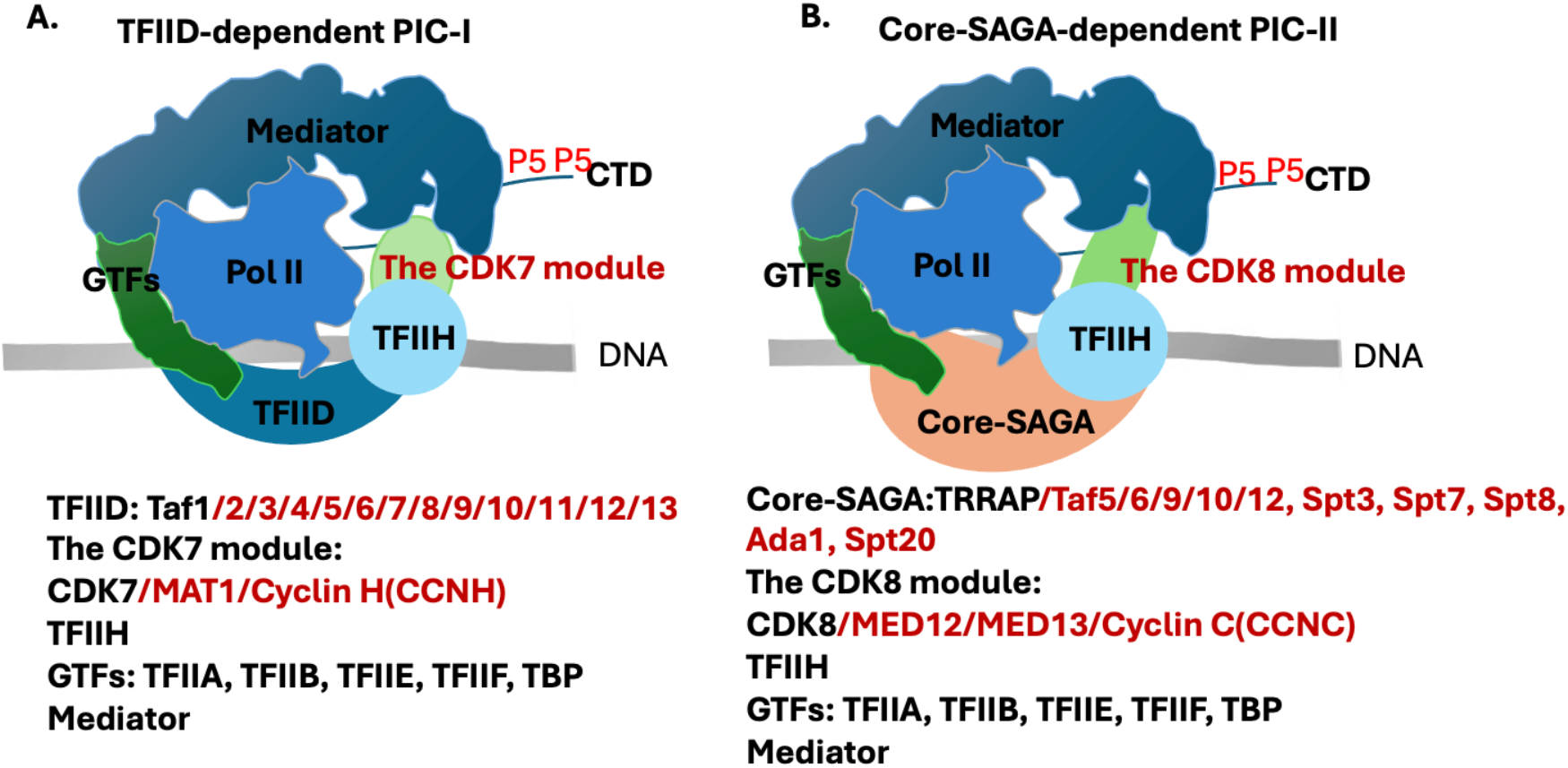
Two forms of pre-(elongation)-initiation complexes (PICs) responsible for the phosphorylation of the Ser5-CTD of Pol II through the CDK7 module and the CDK8 module, respectively. A. The TFIID-dependent PIC-I, including Pol II, Mediator, TFIID, TFIIH, and the CDK7 module. B. The Core-SAGA-dependent PIC-II, including Pol II, Mediator, Core-SAGA, TFIIH, and the CDK8 module. Both share other general transcription factors (GTFs), including TBP, TFIIA, TFIIB, TFIIE, and TFIIF, as well as Mediator.

### The TFIID complex is required to recruit histone kinases, while the Core-SAGA complex is required to recruit acetyltransferases

We previously demonstrated that phosphorylation of the Ser5-CTD is coupled with the generation of fragile nucleosomes with pan-acetylation and pan-phosphorylation (Li, Hunter et al. 2025). Our current results showed that both the TFIID-dependent complex and the Core-SAGA-dependent complex are required to generate the Ser5ph-CTD of Pol II in vivo. As demonstrated above, the TFIID complex is coupled with pan-phosphorylation, while the Core-SAGA complex is coupled with pan-acetylation. Furthermore, based on the coupling of CDK7 and histone phosphorylation and the coupling of CDK8 and histone acetylation, we propose that the CDK7 module is coupled with the TFIID complex, while the CDK8 module is coupled with the Core-SAGA complex. A fundamental question that arises is whether these complexes also recruit the corresponding histone-modifying complexes, in addition to generating Ser5ph-CTD of Pol II. It is well established that Core-SAGA serves as a platform to recruit the H2B de-ubiquitination module, the GCN5 module, and the NuA4 module for the subsequent stepwise acetylation of H2A and H4, de-ubiquitination of H2B, and acetylation of H2B and H3 (Zhang 2024). However, there are no reports on whether or how the TFIID complex acts as a platform to recruit histone kinases.

Interestingly, two early reports showed that Taf1 purified from nuclear extracts has kinase activity (Dikstein, Ruppert et al. 1996, O’Brien and Tjian 1998), suggesting that Taf1 may be an essential platform for recruiting histone kinases, if it is not itself a kinase, similar to the role of Core-SAGA in recruiting acetyltransferases discussed above. Indeed, knockdown of Taf1 in human HEK293T cells led to a dramatic drop in the level of H3S10ph (**Fig. 5A**), suggesting that TFIID is a platform associated with histone kinases. To test this further, Taf1 was pulled down with a monoclonal antibody against human Taf1 and subjected to in vitro kinase assays; the pulldown showed kinase activity toward both H3 and H4 in bulk nucleosomes and toward a short H4 peptide (residues 1–21), but not toward recombinant histone octamers or an H3 peptide (1-21) (**Fig. 5B**). CK2 (casein kinase II) was previously found to associate with Taf1 in humans (Allende-Vega, McKenzie et al. 2008). CK2 has been reported to be specific for H4 (Cheung, Turner et al. 2005, Govin, Schug et al. 2010). Interestingly, recombinant CK2 showed activity toward H3 and H4 in bulk histones and toward the H4 peptide (**Fig. 5C**). To test whether this occurs in vivo, we treated HEK293T cells with the CK2-specific inhibitor CX4945. The level of H4S1ph dropped dramatically in the presence of CX4945 (**Fig. 5D**). We conclude that CK2 is recruited by TFIID (possibly via Taf1) to phosphorylate H4 and possibly H2A during transcription activation. MSKs and RSKs have been reported to be H3-specific kinases (Jin, Wang et al. 1999, Sassone-Corsi, Mizzen et al. 1999, Thomson, Clayton et al. 1999, Wiggin, Soloaga et al. 2002, Soloaga, Thomson et al. 2003). Our Taf1 pulldown contains kinase activity toward H3 (**Fig. 5B**). Although CK2 also showed activity toward H3 in vitro (**Fig. 5C**), we suspect that this activity is non-specific. Whether MSKs or RSKs (both specific for H3S10) are present in Taf1 pulldowns from human nuclear extracts has not been reported; we consider it quite likely, since inhibition of MSKs and RSKs reduces H3S10ph in human cells (data not shown), but further investigation is needed. Interestingly, a short exposure (5 seconds instead of 10 seconds) in an in vitro kinase assay showed H3-specific kinase activity within the CDK11 kinase pulldown (**Fig. 5C**, left bottom), suggesting that CDK11, an essential kinase to activate CDK12 and possibly CDK13 (Liu, Li et al. 2025), could couple with the recruitment of H3-specific histone kinases.

**Figure 5.**
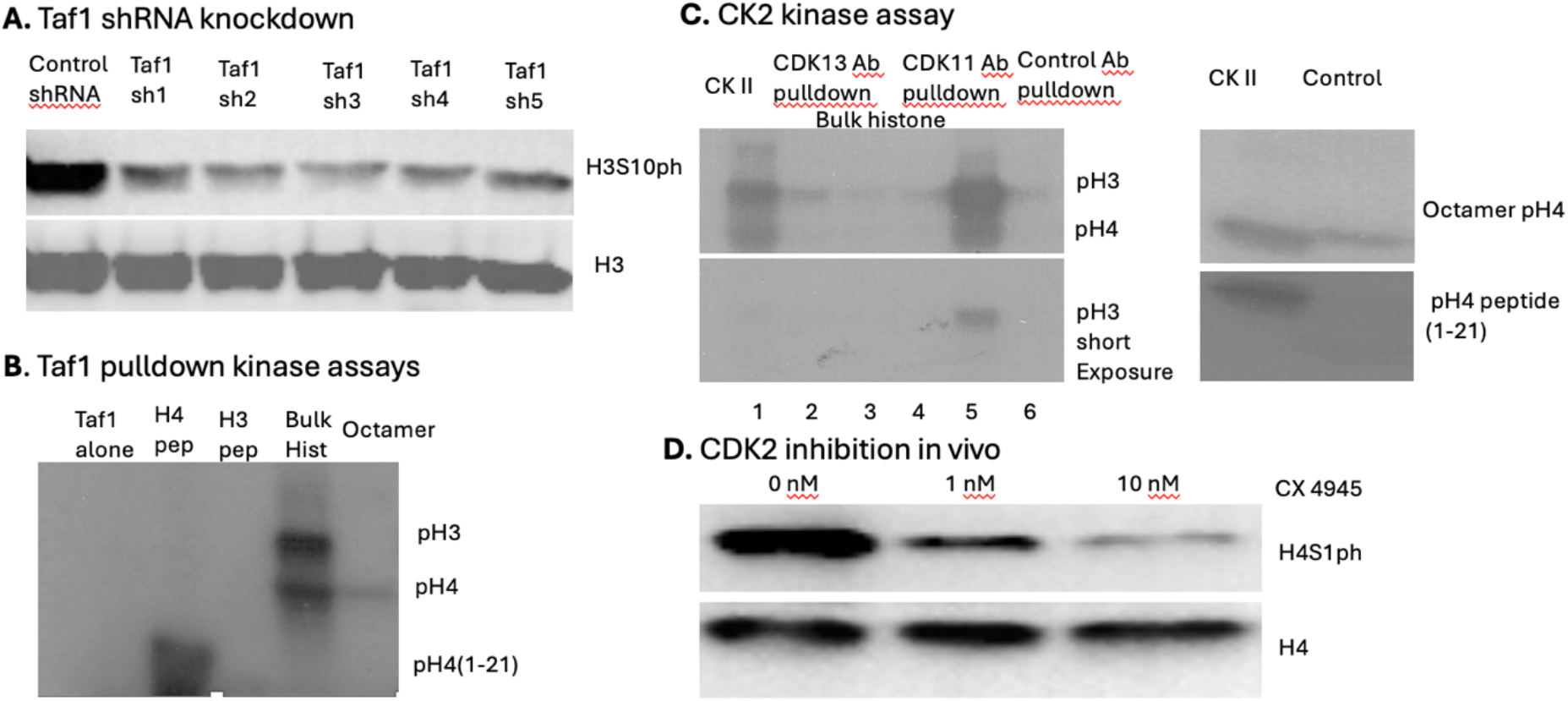
Taf1 is required to recruit histone kinases to phosphorylate at least H3 and H4. **A.** Knockdown of Taf1 leads to a drop in H3S10ph. **B.** Taf1 pulldown from HEK293T cells contains kinase activity toward both H3 and H4 of bulk histone, but weak activity toward H4 from recombinant octamer or N-terminal peptide of H4. **C.** Recombinant casein kinase II (CK2) has activity toward H3 and H4 of bulk histone, H4 from octamer, and H4 peptide**. D.** Inhibition of CK2 by the specific inhibitor CX4945 leads to a dramatic drop in H4S1ph in vivo.

## Discussion

As a core step of the central dogma, gene transcription and its regulation are among the main focuses of modern life science research. However, even after the efforts of numerous generations of scientists since the identification of RNA Polymerase II (Pol II)/B (Pol B) in 1969 by Drs. Robert Roeder (Roeder and Rutter 1969) and Pierre Chambon (Mandel and Chambon 1969), and the characterization of nucleosomes by several groups a few years later (Kornberg 1974, Olins and Olins 1974, Oudet, Gross-Bellard et al. 1975), the working mechanism of this central process remains elusive. As Dr. Peter Vogt and others pointed out in a recent Cold Spring Harbor meeting (Cancer & Genetics: the history and consequences, 3/2025), there is a need to rethink, reflect on, and change our view of gene transcription regulation, since current views fail to explain what we observe in the life sciences. One major point of confusion is how transcription initiation is defined in eukaryotes: as the first formation of a phosphodiester bond between two nucleotides, or as the phosphorylation of Ser5-CTD within the heptad repeats of Rpb1 of core Pol II. The most popular view is that the formation of the first phosphodiester bond between two nucleotides occurs after the phosphorylation of Ser5-CTD of Pol II within the heptad repeats. However, it has been reported that core Pol II and only a few general transcription factors (TBP, TFIIB, TFIIA, and TFIIF) are sufficient to trigger the synthesis of short RNAs in in vitro transcription assays, without TFIID, TFIIE, TFIIH, and the CDK7 module or the CDK8 module (Serizawa, Conaway et al. 1993). Our in vivo data showed that the complete inhibition of phosphorylation of the Ser5-CTD of Pol II by DRB triggers abortive initiation at all active genes, generating large amounts of ∼10–200-nt RNAs in human HEK293T cells (Li, Hunter et al. 2025). This is also true in vitro: DRB blocks elongation but not initiation, as reported by Sharp’s group (Chodosh, Fire et al. 1989). A critical lesson from these discoveries is that phosphorylation of the Ser5-CTD of Pol II is not required for RNA synthesis but is essential for elongation through target genes in eukaryotes, similar to the situation for bacterial RNAPs. For clarity, we propose redefining the phosphorylation of the Ser5-CTD of Pol II as the *initiation of elongation,* or “*elongation-initiation,”* in eukaryotes, since this event is required to convert the phase-separated CTD of Pol II into solvent-accessible docking sites (after chain phosphorylation of Ser5) that recruit the complexes required for 5ʹ capping, additional phosphorylation of the Ser2-CTD of Pol II, and elongation (Boehning, Dugast-Darzacq et al. 2018).

On the other hand, because core Pol II and a few general transcription factors are sufficient to trigger the synthesis of short RNAs, TFIIH is not required to “melt” promoter DNA for this purpose (TBP alone can do so). The exact function of TFIIH therefore needs to be reconsidered. Here, we propose that TFIIH acts as a motor/engine to drive the CDK7 module or the CDK8 module to carry out a chain phosphorylation of the Ser5-CTD within the heptad repeats of Rpb1 of Pol II, similar to the way chromatin remodelers drive histone-modifying complexes along gene bodies (Zhang 2024). Interestingly, the translocase function of this helicase family (within TFIIH, XPB on double-stranded DNA [dsDNA] and XPD on single-stranded DNA [ssDNA]) is underappreciated; the field emphasizes only the originally “assigned” ability of family members to separate double-stranded DNA or RNA, which accumulating data call into question. The energy required to break the hydrogen bonds within dsDNA is quite low, and ATP hydrolysis is not needed to achieve it. DNA-binding proteins such as TBP and TFIIB, or sigma factors in bacteria, are sufficient to melt dsDNA. In the recent structures of Pol II in complex with TFIID, Mediator, and other factors, XPB of TFIIH does not even bind to dsDNA but does bind to the heptad repeats of the Pol II CTD (Chen, Qi et al. 2021, Chen, Yin et al. 2021). Furthermore, most, if not all, Ser5 residues within the heptad repeats are evidently phosphorylated via the translocation activity of TFIIH (acting as an ATP-driven engine), which leads to clear separation of the Ser5ph-CTD Rpb1 band from the unmodified Rpb1 band on electrophoresis gels (Li, Hunter et al. 2025). However, detailed characterization of DRB binding to the catalytic core of XPB or XPD of TFIIH is still lacking.

Another major puzzle in the transcription field concerns the exact functions of the CDK7 module and the CDK8 module. Different functions have been assigned to the two complexes. However, there should be agreement on one main function of these two complexes: the phosphorylation of the Ser5-CTD of Pol II. Triptolide, a compound from a traditional Chinese medicinal plant, was found to completely block the function of TFIIH by covalently modifying the active center of the helicase XPB within the TFIIH complex, thereby completely blocking the phosphorylation of the Ser5-CTD of Pol II (Titov, Gilman et al. 2011). In our hands, DRB likewise completely blocks the phosphorylation of the Ser5-CTD of Pol II (Li, Hunter et al. 2025). We expect that DRB acts through a mechanism similar to that of Triptolide, blocking the function of the XPB helicase, although direct evidence is still lacking. These results suggest that inhibition of TFIIH leads to complete inhibition of the function of both the CDK7 module and the CDK8 module. They further suggest that TFIIH is shared by the two modules, since inhibition of either CDK7 or CDK8 alone has little effect on the phosphorylation status of the Ser5-CTD of Pol II (Li, Hunter et al. 2025). This serendipitous discovery led us to the idea that two complexes may work independently on the Ser5-CTD of Pol II. Two early reports showed that some of the TAF subunits have double occupancy at some promoters (Kuras, Kosa et al. 2000, Li, Bhaumik et al. 2000), suggesting that some genes are controlled by two different elongation-initiation complexes that share these TAF subunits. Indeed, we have now identified TFIID-dependent and Core-SAGA-dependent elongation-initiation complexes with unique compositions (**Fig. 4**). Our characterization of the second elongation-initiation complex may resolve the long-standing puzzle of the two transcription mechanisms observed earlier by others (Basehoar, Zanton et al. 2004, Huisinga and Pugh 2004, Baptista, Grunberg et al. 2017, Warfield, Ramachandran et al. 2017, Donczew, Warfield et al. 2020). Some conclusions derived solely from in vitro TFIID-dependent transcription assays may need to be revisited. VP16-mediated activation involved a Mediator lacking CDK8 (Uhlmann, Boeing et al. 2007), suggesting that VP16 only triggers the formation of the TFIID-dependent elongation-initiation complex in vitro or in vivo. Consistent with this, it has been reported that depletion of either Taf1 (TFIID-dependent) or Spt3/20 (Core-SAGA-dependent) does not lead to complete shutdown of transcription in yeast (Donczew and Hahn 2021). Interestingly, an early report from Anthony Weil’s group showed that introduction of temperature-sensitive mutations within TAF10, a shared essential subunit within both TFIID and Core-SAGA, led to a complete shutdown of RNA production when the temperature was raised from 22°C to 37°C (Sanders, Klebanow et al. 1999), while introducing stop codons before the histone fold domain of TAF10 was lethal (Sanders, Klebanow et al. 1999). This early discovery suggests that depletion of the shared TAF10 caused loss of function of both the TFIID-dependent PIC (PIC-I) and the Core-SAGA-dependent PIC (PIC-II), and hence complete shutdown of transcription, similar to the effects of DRB inhibition and of double depletion of TAF1 and TRRAP in human cell lines.

The functions and working mechanisms of the cell cycle-coupled cyclin-dependent kinases have been studied relatively thoroughly, though fundamental questions regarding the exact functional role of each member and their cognate substrates from CDK1 to CDK6 remain ambiguous (Holt, Tuch et al. 2009, Malumbres 2014). However, the functions and cognate substrates of the transcription-coupled cyclin-dependent kinases, CDK7 to CDK13, remain poorly understood (Malumbres 2014, Fisher and Geyer 2026). With the recent functional characterization of CDK9 (Lee, Liu et al. 2020, Liu, Ramachandran et al. 2020), the function of CDK10/11 (Liu, Li et al. 2025), the identification of the functions and cognate substrates of CDK7 and CDK8 in the current study, and the functional characterization of CDK12 and CDK13 from others (Bartkowiak, Liu et al. 2010), a clear picture of the chain of activation from CDK7 to CDK13 is beginning to emerge (Liu, Li et al. 2025).

It is believed that there are two major types of promoters in eukaryotic genomes: TATA-rich and TATA-less. Furthermore, the TFIID-dependent complex is thought to prefer the TATA-less and GC-rich promoters for housekeeping or constitutively active genes, while the Core-SAGA-dependent complex prefers the TATA-rich and GC-less promoters of stimulus-inducible or highly regulated genes. However, our discoveries suggest that there is no absolute separation. The two complexes may switch at a single promoter during later rounds of transcription, as the corresponding author proposed earlier (Zhang 2024). Recently, we found that there are four major types of fragile nucleosomes that are essential for Pol II to transcribe in eukaryotes; a large number of genes (∼9,000) carry both acetylation and phosphorylation within their gene bodies (Li, Hunter et al. 2025), suggesting that both complexes are involved. More surprisingly, thousands of regulatory non-coding genes use only the Core-SAGA complex to generate Ser5ph-CTD of Pol II but do not require its platform function to recruit acetyltransferases, because JMJD5, which is recruited by a unique CDK9-generated phosphorylation pattern on elongation-active Pol II, cleaves all arginine-methylated histone tails to generate fragile tailless nucleosomes for Pol II to transcribe along gene bodies within all regulatory non-coding genes (Li, Mei et al. 2026, Zhang 2026). To our surprise, the promoters of these thousands of regulatory non-coding genes are not TATA-rich (data not shown). This suggests that the two well-recognized promoter signatures may need to be revisited. However, a significant question remains: if not the promoter sequence, what determines whether the TFIID complex or the Core-SAGA complex is recruited? One possibility is that specific transcription factors determine which complex is recruited.

## Materials and Methods

### HCT116 cell culture and treatment

HCT116 cells were grown in McCoy’s 5A Medium (16600082, Gibco) supplemented with 10% fetal bovine serum (FBS) (Labtech), 100 U/mL penicillin, and 100 μg/mL streptomycin (Gibco) in a humidified incubator at 37°C with 5% CO2. Cells were seeded into 6-well plates at 100,000 cells per well 2 days before treatment with 0.5 mM IAA (I5148, Sigma), 250 nM ZS3-025, or both for 2 h, 6 h, and 24 h. After two washes in PBS, whole-cell extracts were prepared by direct lysis in RIPA buffer. 5×106 cells were collected from each condition and incubated for 10 min on ice with 200 μl lysis buffer supplemented with protease and phosphatase inhibitors (HY-K0012, MCE). After centrifugation at 13,000 rpm for 10 min at 4°C, the supernatant was collected, and the protein concentration was measured. Equal amounts of total protein from each sample were mixed with SDS-PAGE sample loading buffer and denatured by heating. Protein samples were separated by SDS-PAGE and subsequently transferred onto PVDF membranes. Membranes were blocked with 5% milk and incubated with primary antibodies against the proteins of interest. After washing with TBST, membranes were incubated with the corresponding HRP-conjugated secondary antibodies. Protein bands were visualized using an enhanced chemiluminescence (ECL) detection system.

### Yeast Culture and IAA Treatment

Five yeast strains were cultured in YPD with 2% glucose at 30°C with shaking at 260 rpm. Cells were grown to logarithmic phase before treatment. Cells were treated with indole-3-acetic acid (IAA) at a final concentration of 0.5 mM. Samples were collected at four time points: 0 min (untreated control), 30 min, 2 h, and 6 h following IAA treatment. For each time point, yeast cells were harvested by centrifugation. Cell pellets were washed with ice-cold sterile water to remove residual culture medium and immediately processed for protein extraction or stored at −80°C until use. Yeast cell pellets were resuspended in ice-cold protein extraction buffer supplemented with protease and phosphatase inhibitor cocktails. Yeast cells were transferred to tubes containing an equal volume of 0.5-mm glass beads (9834, RPI). Cell disruption was performed using a high-speed vortex mixer. Samples were subjected to 4 cycles of 1 min of vigorous vortexing, with 2 min of cooling on ice between cycles to prevent excessive heating. Following cell disruption, a hole was made in the bottom of each sample tube using a 22-gauge × 1.5-inch needle. Each tube was placed on top of a new, clean collection tube and centrifuged at 4,000 rpm for 2 min at 4°C to separate the glass beads from the protein-containing lysate. The upper tube containing the glass beads was removed. The pellet in the lower collection tube was resuspended by gently flicking the tube. The samples were then centrifuged at 14,000 rpm for 25–30 min at 4°C to remove insoluble debris. The resulting supernatants were carefully transferred to fresh pre-chilled tubes and used for subsequent protein quantification and Western blot analysis.

### Taf1 siRNA knockdown

Human Taf1 shRNA plasmids are purchased from Sigma. 293T cells are seeded in a 6-well plate one day before transfection. 2 μg of control or Taf1 shRNA is transfected into cells with Lipofectamine 2000. 48 hours later, cells are harvested and lysed with RIPA buffer. Equal amount of total cell lysate is loaded to SDS PAGE gel, and transferred to the PVDF membrane, and probed with H3S10ph antibody. The same membrane is later stripped with stripping buffer and re-probed with H3 antibody.

### Taf1 pulldown kinase assay

Taf1 antibody is purchased from Santa Cruz Biotechnology. 293T cell nuclear extract is incubated with Taf1 antibody overnight in the cold room, and protein G beads are added for an additional one-hour incubation. The protein G pulldown product is spin down and extensively washed with PBS buffer with 5% glycerol. The protein G pulldown product is used for a kinase assay using bulk histone, histone octamer, or histone peptides as substrate in the presence of P32 labeled-ATP at 37 °C for half an hour. The reaction is separated by SDS-PAGE gel, and the gel is dried with a vacuum pump and heated at 80 °C. The radioactive signal is detected with Kodak X-ray film.

### CK2 Kinase assay

CK2 is purchased from New England Biolabs. CDK11 or CDK13 antibody is used for the CDK11 or CDK13 pulldown, respectively, with the procedure the same as the Taf1 pulldown. The kinase assay is carried out in the same way as previously described for the Taf1 kinase assay.

### CK2 inhibition assay

293T cells are seeded in a 6-well plate and cultured overnight. CX-4945 at the indicated concentration is added to the culture medium. Cells are later lysed with RIPA buffer, and an equal amount of lysate is loaded for blotting detection with H4S1 and H4 antibodies.

| ANTIBODIES | RESOURCE | IDENTIFIER |
|---|---|---|
| H3S10 | Cell signal | #3377 |
| Histone H2A/H4S1ph | Active | #39115 |
| H3K9ac | Active | #61952 |
| H4K12 | Active | #39066 |
| Pol II (8WG16) | Santa Cruz | sc-56767 |
| Ser5ph-CTD of Pol II | Cell signal | #13523T |
| H3 | Abcam | #1791 |

## Acknowledgments

We thank National Jewish Health and the University of Colorado Anschutz Medical Campus for providing the collaborative environment in which this work was initiated. We thank Shanxi Medical University for support during the relocation of Gongyi Zhang’s group. We thank Dr. Steve Hahn of the Fred Hutchinson Cancer Research Center for sharing Taf1-AID and SPT3/20-AID yeast strains. We thank Drs. Alex Ruthenburg and Gonen Memisoglu from the University of Chicago for their Srb10-AID, Kin28-AID, and Kin28-AID with Srb10-D304A strains. We thank Drs. Ernst Schonbrunn and Justin M. Lopchuk of Moffitt Cancer Center for ZS3-025. We thank Donovan Mini and Derek Abbott for their early attempts at some experiments. We would like to thank Yongmei Jiang, Cheng-Yuan Zhang, Dong-Xiao Li, Peng Sun, Yun-Xia Jiang, Shi-Jun Jiang, and Cheng-Mei Li for financial support. We thank Dr. Fangkun Ning for final editing and suggestions. This work was initially supported by NIH grant R01-GM135421 (G.Z.) and was completed with startup funds from Shanxi Medical University.

## Contributions

G.Z. conceived the concepts; G.Z. and R.Z. designed the experiments, conducted data analysis, and wrote the manuscript. L.L., H. Liu, and S.S. carried out most of the experiments. Q.Z. performed some experiments. D.D. and D.H. provided the TRRAP-AID cell line and suggestions. E.S. and J.L. provided the PROTAC against Taf1 and suggestions. Haitao Li provided suggestions on the overall study.

---

**Fig. S1.**
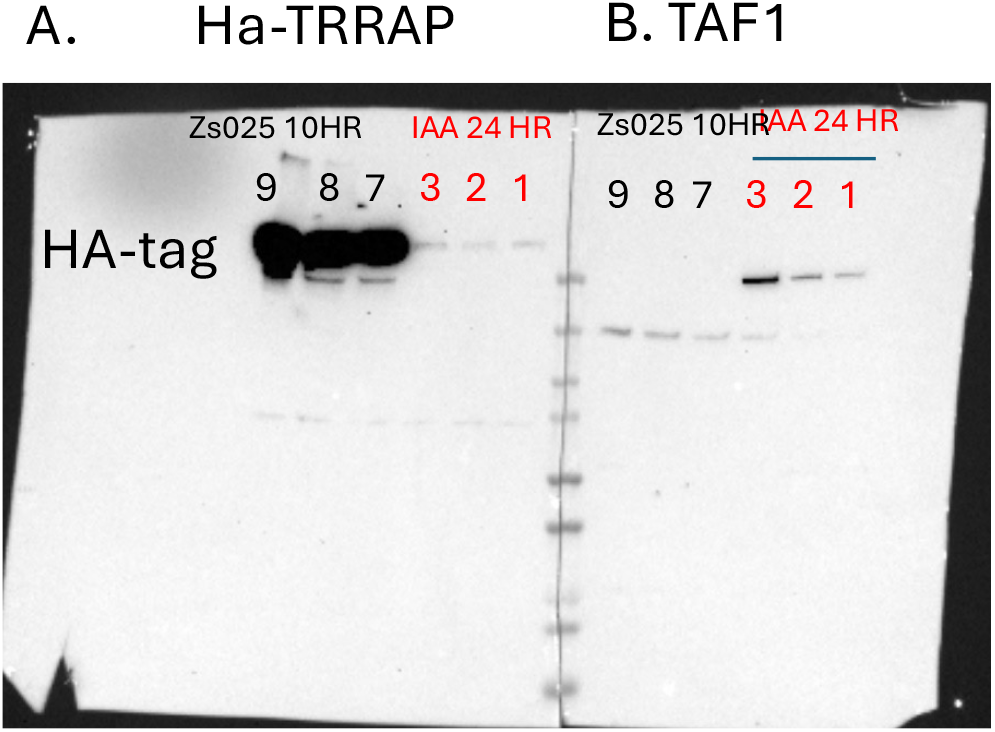
Acute removal of TRRAP and Taf1 in HCT116 cell. A. HA-TRRAP staining. B. Taf1 staining. Sample 1,2,3 of extracts from HCT116 cells treated with IAA for 24 hrs;Sample 7, 8,9, extracts from HCT116 cells treated with PROTAC ZS-025 for 10hrs.

**Fig. S2.**
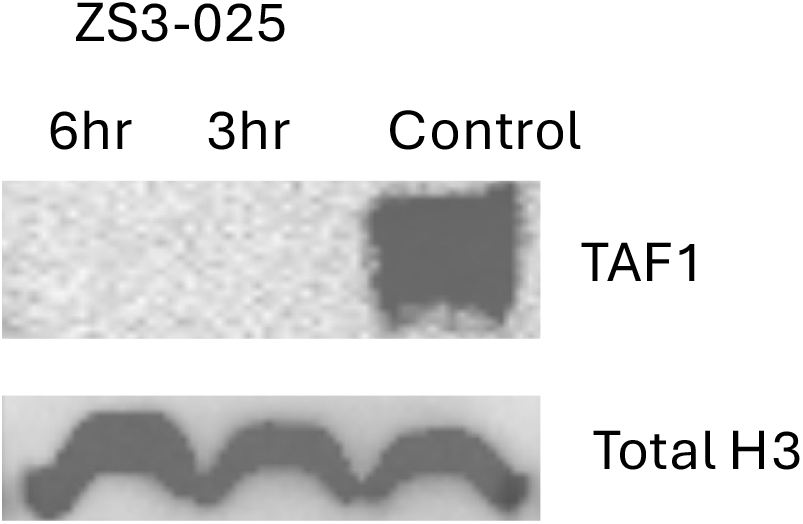
ZS3-025 is a specific PROTAC for Taf1. Adding ZS3-025 to HCT116 cells leads to degradation of Taf1 in 6 hrs.

**Fig. S3.**
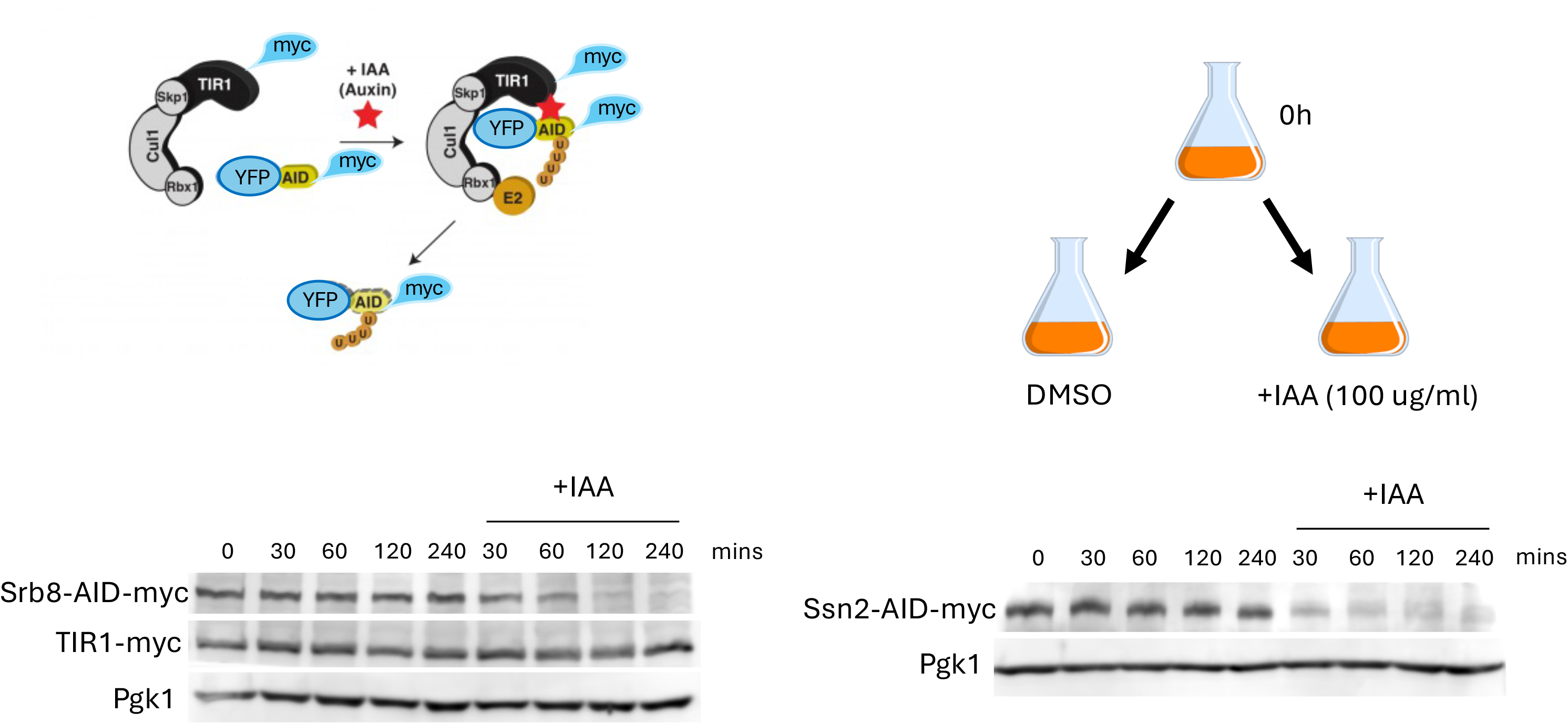
Examples of acute removal of Srb8 and Med13 (Ssn2) in yeast. All others, GEM262 (Kin28-AID), GEM47 (Srb10-AID), and GEM280 (Kin28-AID and Srb10-dead kinase mutation) have follow the same Verification steps (supplied by Dr. Gonen Memisoglu, University of Chicago).

## Notes

Conflict of interest: GZ holds equity in NB Life Laboratory LLC, Colorado.

### Competing Interest Statement

G.Z. holds equity in NB Life Laboratory LLC, Colorado, USA

